# Beyond DNA damage response - ChiZ regulates cell division and polar elongation across different environmental conditions in *Mycobacterium smegmatis*

**DOI:** 10.64898/2026.11.29.770089

**Authors:** Anusuya Nepal, Fatimoh I. Egbinola, Gwyneth Untalan, Manuel A. Chavez, Ghada G. Abdo, Devanshi R. Patel, Cara C. Boutte

## Abstract

Mycobacteria possess a complex and multilayered cell envelope that is important for cellular integrity and stress survival. Mycobacteria must regulate this cell envelope to survive different stresses encountered during infection and antibiotic exposure. Certain stresses, such as DNA damage and carbon limitation, cause changes in the balance of cell elongation to division. However, the genetic regulatory pathways driving these regulatory events in mycobacteria are poorly understood. Here, using *Mycobacterium smegmatis,* we characterize ChiZ, a LysM domain containing protein homologous to the *Bacillus subtilis* DNA-damage induced cell division inhibitor YneA. We show that ChiZ is a condition-dependent regulator of both cell division and elongation. During DNA damage, ChiZ is a division inhibitor, but it serves as a division activator during log phase growth. Through comparative Tn-seq screening of wild-type and Δ*chiZ* strains, we show that ChiZ is important for adapting to metabolic stress, independent of the DNA damage response. During carbon limitation, ChiZ inhibits cell elongation and promotes tolerance to meropenem. Overall, our results suggest that ChiZ acts as a condition-dependent regulator of both cell division and elongation in response to different stress.

**Importance:** Bacterial cell walls consist of a single-molecule network that surrounds the cell. As a single molecule, it is rigid – this is good for the bacteria because it is protective. However, bacterial cell walls must also be dynamically regulated to allow for growth and division under a variety of environmental conditions. In this work, we expand characterization of a protein – ChiZ - that helps to regulate the dynamism of the cell wall in Mycobacteria, a group of bacteria that includes the important pathogen *Mycobacterium tuberculosis.* We find that ChiZ helps to regulate the cell wall in DNA damage, under rapid growth, and under carbon limitation, and that it can regulate both the cell division and cell wall elongation processes.

## Introduction

The mycobacterial cell envelope is a complex multilayered structure that provides mechanical strength and cell shape, in addition to mediating interactions with the immune system and providing tolerance to antibiotics during infection (1). The structural core of the cell envelope is the cell wall, which is comprised of an inner thick layer of peptidoglycan that is covalently linked to arabinogalactan, which in turn is esterified with long-chain mycolic fatty acids that make up the outer membrane (2). Unlike many rod-shaped bacteria that elongate by inserting new cell wall material laterally, mycobacteria grow by expanding these multilayered structures through polar elongation (3). Under different host-mediated as well as environmental stresses, mycobacteria regulate their growth and division by remodeling and regulating their cell wall (4–12). This regulation helps them persist within the host cell during infection and can contribute to antibiotic tolerance (1).

DNA damage is an important stress that bacteria must respond to in order to maintain the integrity of their genomes (13, 14). Bacteria respond to DNA damage by activating DNA repair pathways (15–17) and also by inhibiting cell division to allow for DNA repair prior to cytokinesis (18–20). Cell division in bacteria requires assembly and activation of a protein complex called the divisome, which builds new cell wall material at the midcell to separate the daughter cells (21, 22). While inhibition of cell division during DNA damage is a conserved phenomenon, the mechanism of the inhibition varies between species (Kawai *et al.*, 2003a; Simmons *et al.*, 2008; Mo and Burkholder, 2010a; Modell *et al.*, 2011; Modell *et al.*, 2014; Yang *et al.*, 2026; Nepal *et al.*, 2026b). In *B. subtilis*, *yneA* is a small gene that is adjacent to, and transcribed divergently from *lexA,* the key regulator of the DNA damage response (15, 23). *yneA* is repressed by LexA (23) and it encodes a small transmembrane protein with a LysM domain. Upon DNA damage, YneA is translated and binds to and inhibits FtsW which represses cell division by blocking the synthesis of septal peptidoglycan (27, 29, 30). LysM domains are small periplasmic domains that bind peptidoglycan (31) and have a variety of cell wall associated functions (32). In *B. subtilis* YneA, the LysM domain is thought to bind peptidoglycan as it comes out of FtsW (27).

In the *Mtb* and *Msmeg* genomes, there is a LysM domain-containing protein named ChiZ (Rv2719c, MSMEG_2742), encoded by a gene that is also adjacent to or near the *lexA* gene and divergently transcribed, like *yneA* in *B. subtilis* (33). This protein was proposed to be an inhibitor of cell division under DNA damage and was shown to be induced in conditions causing DNA damage (34). ChiZ has a LysM domain, is localized to poles and septa, interacts with FtsI and interferes with division when overexpressed (34, 35). However, these studies did not examine what happens when *chiZ* is knocked out and cells are exposed to DNA damage.

Other environmental and physiological stresses such as nutrient limitation, oxidative stress, and hypoxia also regulate the bacterial cell cycle by altering the balance of growth and division (36–43). Nutrient availability strongly influences cell size, with starvation triggering cell shortening across diverse bacterial species (37, 42, 44–46). In model organisms like *B. subtilis* and *E. coli,* the genetic pathways linking nutrient sensing to cell division and size reduction have been defined (36–38). In *Mycobacterium smegmatis*, carbon limitation alters the cell cycle by triggering reductive cell division, producing noticeably shorter cells (46); however, the regulatory pathways responsible for mediating this phenomenon have not yet been identified.

In this work, we examine the role of *chiZ* under DNA damage and other conditions in *M*. *smegmatis*. Our results show that *chiZ* has a limited role in responding to DNA damage. However, ChiZ also promotes cell division during normal growth. To better define ChiZ’s function, we performed Tn-Seq on wild-type and Δ*chiZ* strains in the presence and absence of genotoxic stress. Our findings suggest that *chiZ* is important in metabolic stress, irrespective of DNA damage. Furthermore, we show that ChiZ regulates cell length and peptidoglycan synthesis during carbon limitation, likely by modulating cell elongation. Loss of *chiZ* increases meropenem sensitivity under nutrient limitation and in log phase. Together, these results demonstrate that ChiZ acts as a regulator of both cell division and elongation in different environmental conditions. We find *chiZ* homologs in species distributed across the Actinobacterial Phylum, suggesting that our results could be relevant to many other species.

## Results

### *chiZ* has a limited role in regulating cell division and survival under DNA damage

*chiZ* is induced during DNA damage and has been proposed to function as a cell division inhibitor (34). To determine whether *chiZ* is required for inhibition of cell division during DNA damage, we compared the cell lengths and survival of wild type (WT), Δ*chiZ*, and the complemented strain (Δ*chiZ*::*chiZ*) following mitomycin C (MitoC) and UV exposure. Wild-type cells increase in cell length in both conditions due to inhibition of cell division (Average increase in MitoC = 3.8 microns, in UV = 2.5 micron) (Fig. 1ABCD), as has been observed previously (47). While the Δ*chiZ* strain also becomes longer under MitoC treatment, the effect is smaller (Average increase in MitoC = 1.6 microns) (Fig. 1AB). In UV treatment, the Δ*chiZ* strain does not become significantly longer (Average 0.8 microns, insignificant) (Fig. 1CD). If ChiZ were the sole inhibitor of cell division under these conditions, we would expect to see no increases in cell length after treatment. The decreased effect size observed in MitoC indicates that ChiZ does help inhibit cell division under this conditions, but that there are other cell division inhibition systems that are also active to cause the observed increases in cell length in the Δ*chiZ* mutant. In UV treatment, it may be that the other putative inhibitory system is not active, and ChiZ serves as the major cell division inhibitor.

**Figure 1:**
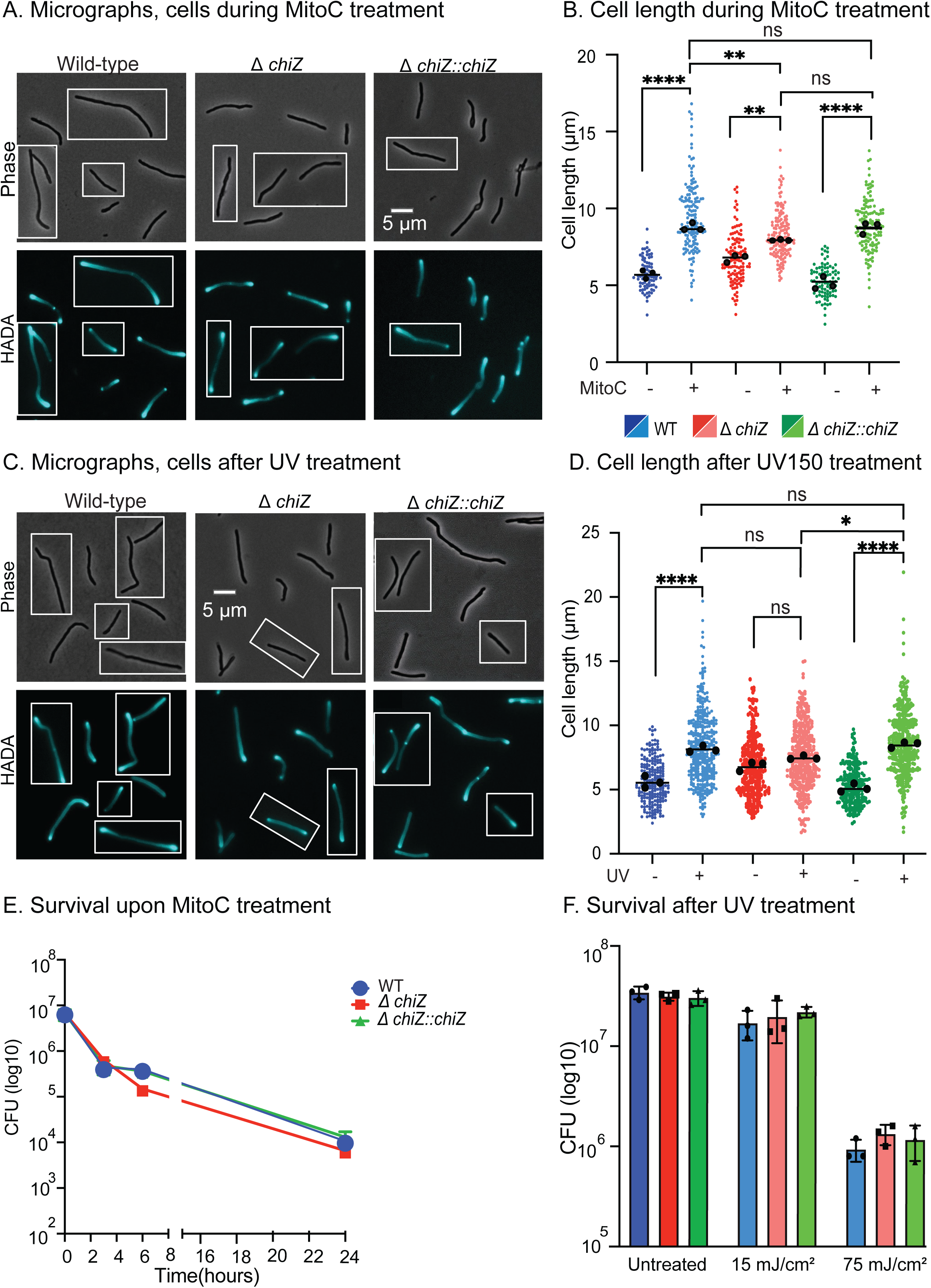
*chiZ* has a limited role in regulating cell division and survival under DNA damage. **A.** Representative phase contrast (Phase) and fluorescent micrographs of wild-type mc^2^155, Δ*chiZ* and complemented strain Δ*chiZ*::*chiZ* treated with 350 ng/mL of mitomycin C for 5 hours. Active peptidoglycan synthesis at cell poles and septa is visualized using HADA staining (pseudocolored cyan). Scale bar represents 5µm and applies to all images. **B.** Cell length distributions of WT, Δ*chiZ*, and Δ*chiZ*::*chiZ* strains before and after 350ng/ml MitoC treatment. Treated-cell counts were 346 for WT, 414 for Δ*chiZ*, and 361 for Δ*chiZ*::*chiZ*, pooled across three biological replicates. Untreated cell counts are in Figure 2. Black horizontal lines indicate the mean cell length for each condition, and black dots represent the means of individual biological replicates. Statistical significance was evaluated using a one-way ANOVA test with Tukey’s multiple comparison test, with *p* < 0.05 considered significant. Statistics were performed on the replicate mean values. **C.** Representative phase contrast (Phase) and HADA fluorescent micrographs of WT, Δ*chiZ*, and complemented strain Δ*chiZ*::*chiZ.* The cells were exposed to 15 mJ/cm^2^ of UV light and then cultured for 4 hours before HADA staining and imaging. **D.** Cell length distributions of cells from (C). UV-treated-cell counts were 371 for WT, 399 for *ΔchiZ*, and 397 for *chiZ::chiZ*, pooled across three biological replicates. Statistics were performed as in (B). **E.** Colony-forming units over time in WT, Δ*chiZ*, and complemented Δ*chiZ*::*chiZ* strains during treatment with 350 ng/mL MitoC. There are no significant differences between strains. **F.** Colony-forming units in WT, Δ*chiZ*, and complemented Δ*chiZ*::*chiZ* strains untreated and following exposure to 15 and 75 mJ/cm² UV irradiation. Samples were irradiated and then immediately serially diluted in 7H9 broth and plated on LB agar. There are no significant differences between strains.

We next investigated whether *chiZ* influences survival after DNA damage. Treatment with 350 ng/mL of MitoC resulted in a progressive reduction in visible cell counts across all the strains over 24 hours, with similar survival patterns observed in WT, Δ*chiZ*, and Δ*chiZ*::*chiZ* (Fig. 1E). Similarly, exposure to UV irradiation at 15 and 75 mJ/cm^2^ reduced bacterial survival, with comparable survival observed among WT, Δ*chiZ*, and Δ*chiZ*::*chiZ* strain at the higher UV dose (Fig. 1F).

Together, these findings suggest that *chiZ* contributes to inhibition of cell division under DNA damage, but that this effect varies depending on the type of DNA damage. ChiZ does not impact survival following DNA damage under the conditions tested. In previous work, overexpression of ChiZ in *Msmeg* was shown to inhibit cell division (48) (Fig. S1A). We recently found that SepIVA, an essential divisome activator, delocalizes during DNA damage (47). We therefore tested whether localization of SepIVA is sensitive to the presence of *chiZ* in DNA damage, but we found no effect on SepIVA localization (Fig.S1B), indicating that ChiZ does not function through regulation of SepIVA.

### *chiZ* contributes to normal growth and activates cell division in log phase

Previous work showed that *chiZ* transcription is induced under DNA damage, but did not examine its expression during log phase (48). We noticed that the knockout strain grew slowly during culturing, so we further explored the log phase phenotypes. In growth curve assays, we confirmed that Δ*chiZ* grew more slowly than WT, and complementation with *chiZ* largely restored the doubling time (Fig. 2A). Microscopy showed that Δ*chiZ* cells were slightly longer relative to WT, and the complemented strain had a cell length comparable to WT (Fig. 2B,C). Since mycobacteria elongate through polar peptidoglycan synthesis (3, 49), we examined whether the increased cell length observed in Δ*chiZ* was due to changes in polar elongation, using a fluorescent D-amino acid pulse-chase assay (50). However, we found no significant differences in elongation rate at either the old or new poles between the three strains (Fig. 2D); thus, we infer that ChiZ helps promote division during log phase, but does not impact polar elongation. We also tested whether deletion of *chiZ* affects sensitivity to meropenem, a carbapenem antibiotic that inhibits peptidoglycan cross-linking (51). Following meropenem treatment, Δ*chiZ* showed reduced survival compared to WT (Fig. 2E), indicating that ChiZ promotes intrinsic tolerance to meropenem, presumably by helping to control peptidoglycan metabolism. We did not observe any difference between the strains in the MIC to meropenem (Fig. S2). Together, these results suggest that ChiZ contributes to normal growth rate and promotes both cell division and antibiotic tolerance in log phase, independent of its role in the DNA damage response. Notably, previous work (35, 48) and our studies in DNA damage (Fig. 1) indicate that ChiZ is an inhibitor of cell division, but this work in log phase indicates that it can also function as an activator. These opposing functions might be mediated by differences in expression, or through the activity of other proteins that could shift ChiZ’s activity through interactions or modifications.

**Figure 2:**
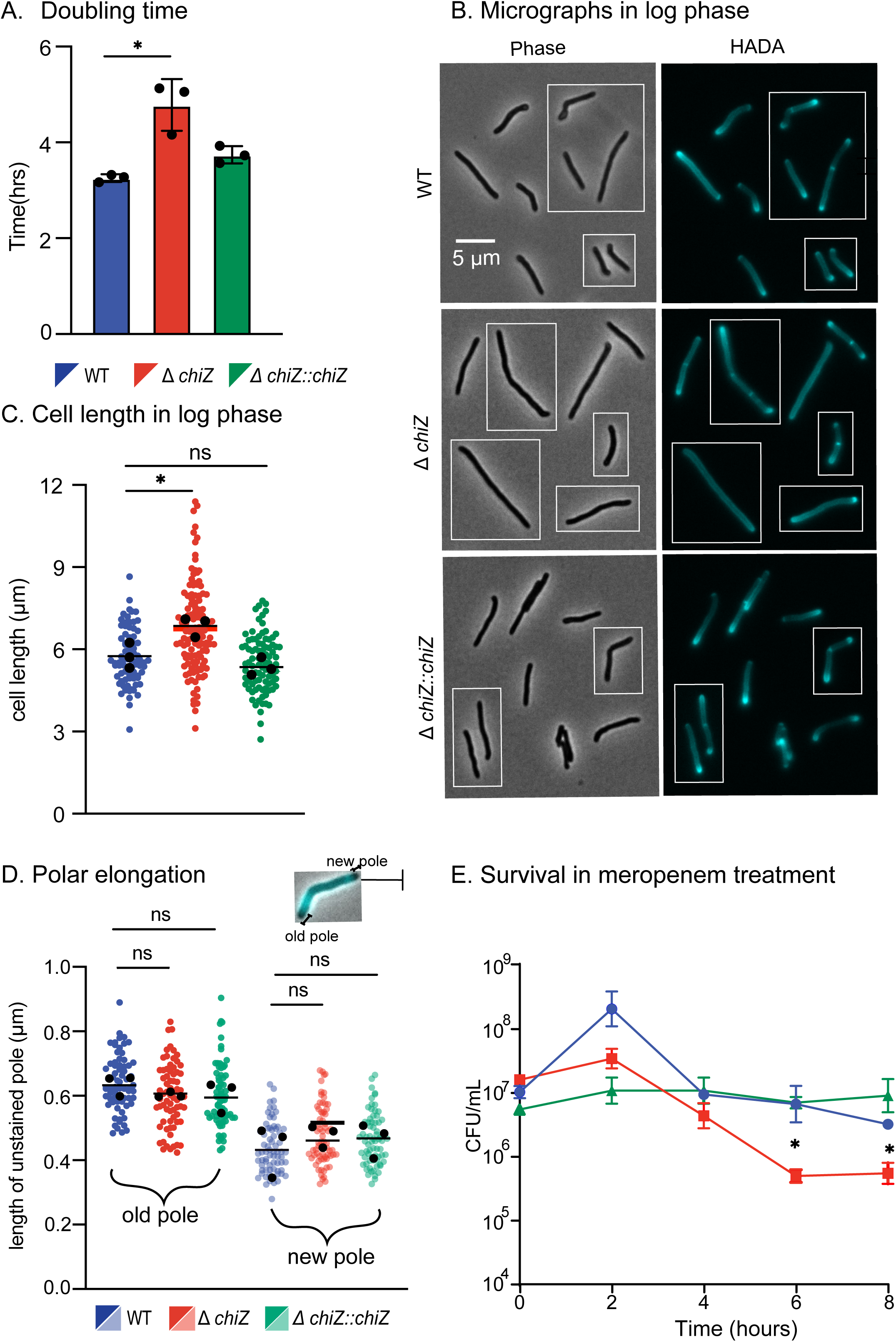
*chiZ* contributes to normal growth and activates cell division in log phase. **A.** Doubling times of WT, Δ *chiZ* and Δ *chiZ*::*chiZ* strains. Three biological replicates of each strain were used. Error bars represent standard deviation. \**p* ≤ 0.01, p value was calculated using unpaired-test. **B.** Representative phase contrast (left) and HADA stained (right) micrographs of the WT, Δ*chiZ* and Δ *chiZ*::*chiZ* strains in log phase. The scale bar is 5 µm and applies to all images. **C.** Analyzed cell length of a total of 300 cells over 3 biological replicates of strains from panel B. Black horizontal lines indicate the mean cell length for each condition, and black dots represent the means of individual biological replicates in the superplot. *, p≤ 0.01. The p-value was calculated using an un-paired *t*-test on the replicate mean values. **D**.HADA pulse-chase analysis of polar growth during logarithmic growth. Mid-log phase cultures were stained with HADA for 2 hours, washed and chased in fresh media for 45 minutes prior to fixation and imaging. Polar elongation at both the old and new poles from 210 cells across three biological replicates of WT, Δ *chiZ* and Δ *chiZ*::*chiZ* was determined by measuring the length of the unstained part after HADA pulse-chase. **E.** Colony Forming Units (CFU) for WT, Δ *chiZ* and Δ *chiZ*::*chiZ* strains at different time points after addition of 30 µg/mL meropenem treatment to the growth media. p-value was calculated using two-way ANOVA.

### TnSeq in both log phase and DNA damage implicate *chiZ* in metabolic responses

To identify genetic pathways that are linked to *chiZ* during normal growth and under genotoxic stress, we performed transposon sequencing (Tn-Seq) on WT and Δ*chiZ* strains under both untreated and mitomycin C treated conditions. The results showed that many genes became more important for survival in Δ*chiZ* than in WT under both conditions (Fig. 3). Interestingly, there is a significant overlap in genes that are important for survival in the absence of *chiZ* in both conditions (Fig. 3B, Table 1, Table S1). This corroborates our experimental results showing that ChiZ has functions independent of DNA damage (Fig. 2). We identified the functional category of each gene important for survival in the absence of *chiZ* in both conditions using the KEGG BRITE annotations (52) and found many of these genes are involved in metabolic processes including carbohydrate metabolism, sulfur metabolism, and oxidative metabolism (Fig. 3, Table 1). The overlap of the gene lists imply that ChiZ’s functions in log phase growth are likely to also be at least partially active during DNA damage.

**Figure 3:**
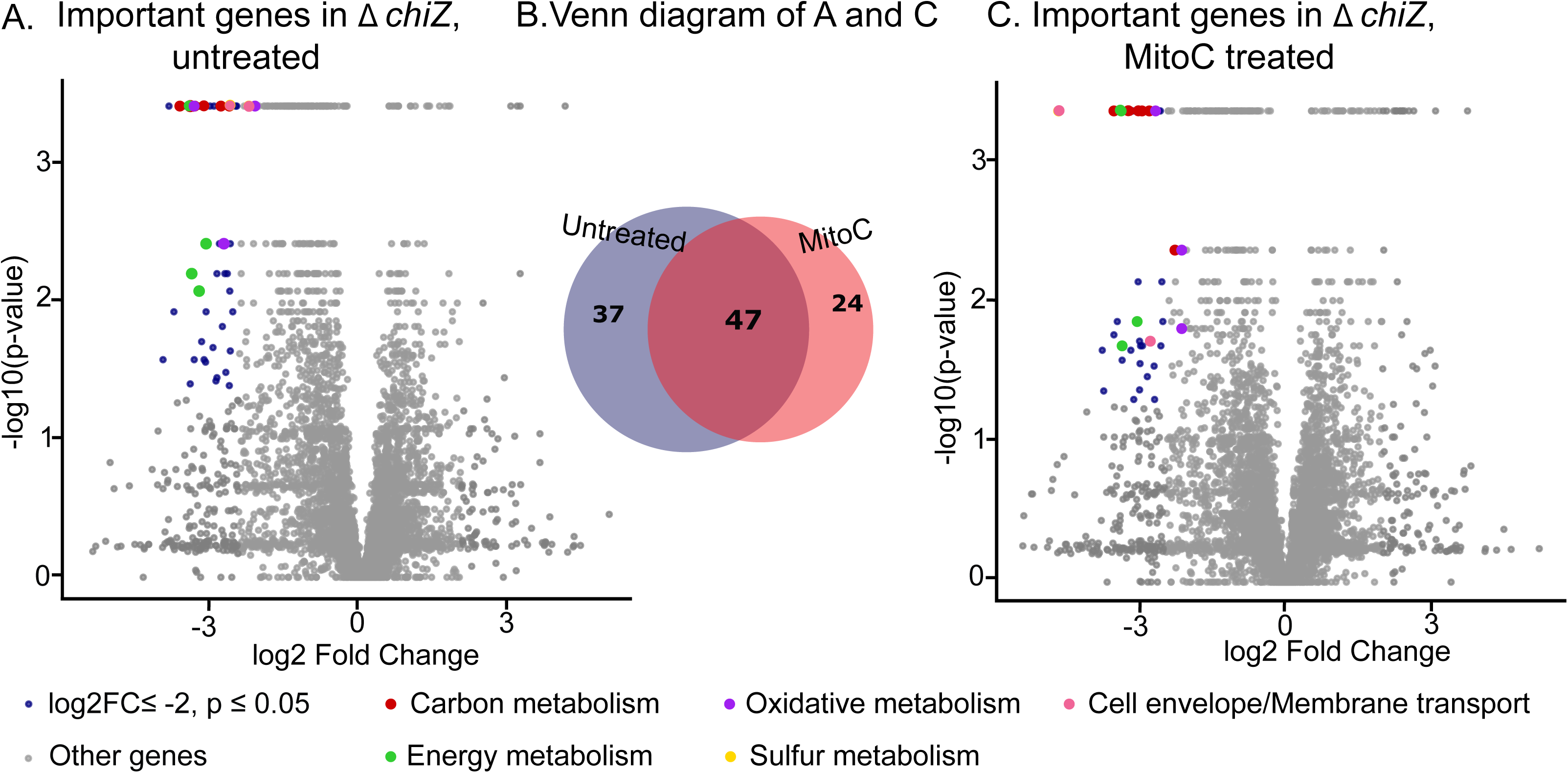
TnSeq in both log phase and DNA damage implicate *chiZ* in metabolic responses. **A.** Volcano plot of genes organized by their relative frequency of transposon insertions between the WT and Δ*chiZ* strain in normal growth on LB plates. The x-axis represents log2 Fold Change (log2FC) in insertions, and the y-axis represents -log10(adjusted p-value). Navy points highlight statistically significant genes with highly reduced transposon insertion reads in Δ*chiZ.* Genes of interest are categorized by their functional role and color coded, see legend. **B.** Venn diagram illustrating the overlap in the number of genes that are significantly important for survival (log2FC ≤ -2; adjusted p-value ≤ 0.05) in the Δ*chiZ* relative to the WT in both conditions tested. **C.** Volcano plot of genes organized by their relative frequency of transposon insertions between the WT and Δ*chiZ* strain after treatment with Mitomycin C. Data organization and color coding as in (A).

**Table 1.**
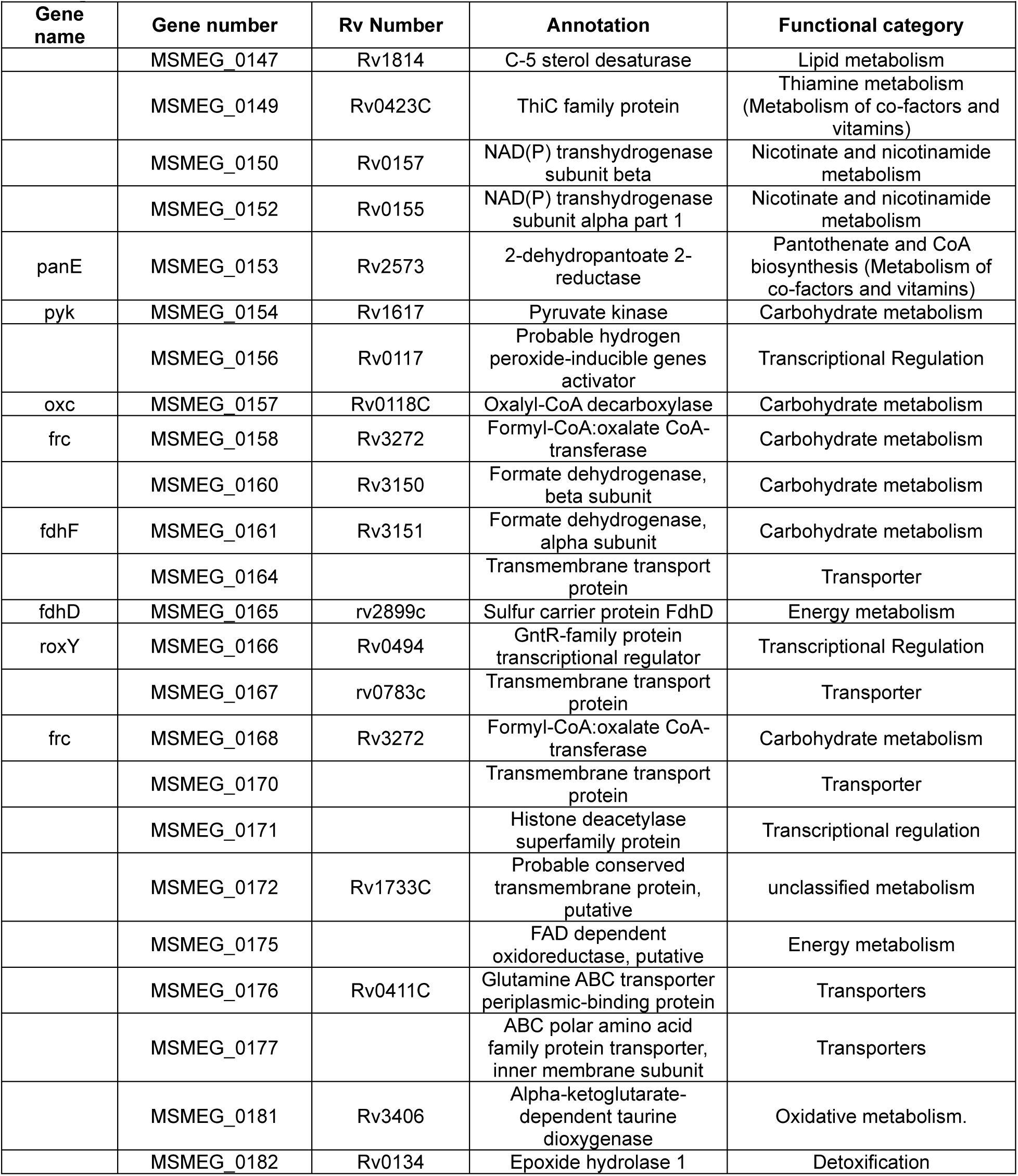
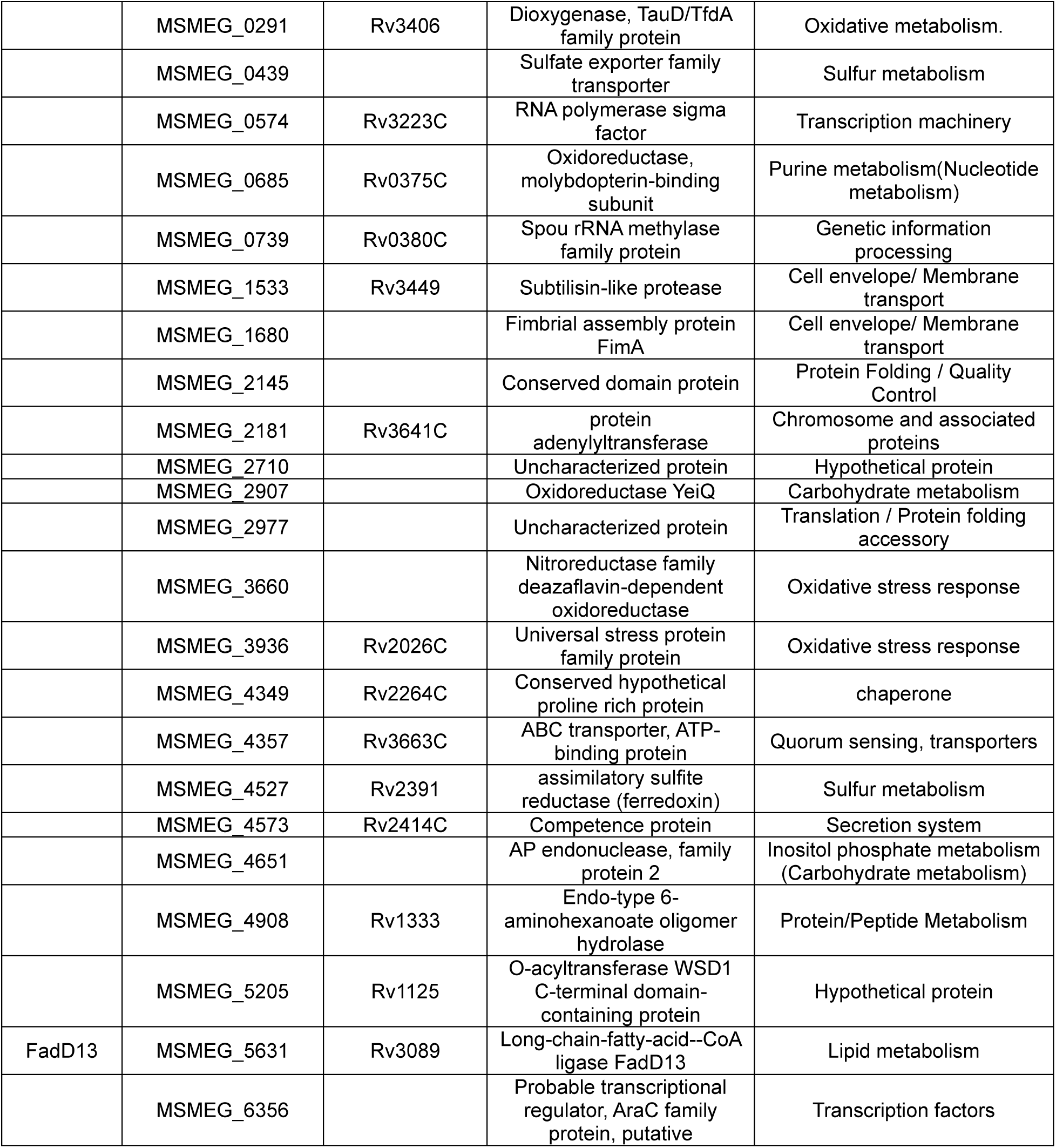
Genes important for survival in the absence of *chiZ* in both log phase and DNA damage.

### *chiZ* inhibits cell elongation and promotes meropenem tolerance during carbon limitation

Our Tn-seq analysis identified several carbon metabolism and oxidative stress genes that were important for fitness in the Δ*chiZ* strain, irrespective of DNA damage (Fig. 3, Table 1). We tested the Δ*chiZ* strain under oxidative stress and did not observe any phenotypes (Fig. S3 ABC). Because mycobacteria adjust cell wall synthesis depending on nutrient availability (53), we asked whether ChiZ might also be involved in regulating the cell wall during nutrient stress. We examined cell morphology during carbon limitation, where Tween 80 is the only available carbon source – previous work has shown that this condition causes *Msmeg* to arrest elongation and undergo reductive division (54). As expected, WT cells reductively divided, becoming very short (Fig. 4A,B). However, Δ*chiZ* cells remained significantly longer than WT and Δ*chiZ*::*chiZ* cells, indicating that ChiZ contributes to cell length regulation during nutrient limitation. HADA labelling showed greater relative fluorescence intensity at both the poles in the Δ*chiZ* strain compared to WT, while the HADA intensity in the mid-cell was lower (Fig. 4C), suggesting that ChiZ represses peptidoglycan metabolism at the poles, and may stimulate peptidoglycan metabolism at the septum in the carbon limitation condition. To distinguish whether the increased cell length in the Δ*chiZ* strain was caused by increased polar elongation or decreased cell division, we performed a HADA pulse-chase assay, in which we HADA stained the cell wall during carbon limitation, then washed out the HADA and chased for an hour while carbon limitation continued. We then measured the length of the unstained poles of cells from each strain and found that Δ*chiZ* cells exhibited much more elongation at both poles than the WT and Δ*chiZ*::*chiZ* cells (Fig. 4D). This result contrasts with the log phase results where the strains had statistically equivalent elongation (Fig. 2D). Deletion of *chiZ* showed no effect on viability during carbon limitation alone (Fig. S3D); however, exposure to meropenem during carbon limitation resulted in decreased survival in the Δ*chiZ* strain compared to the WT and complemented strains (Fig. 4E). Together, these results indicate that ChiZ helps to repress polar elongation during carbon limitation (Fig. 4D) but not during log phase (Fig. 2D), while it may activate cell division in both conditions (Fig. 2C, 4BC). ChiZ also promotes survival during meropenem exposure under both carbon limitation (Fig 4E) and log phase conditions (Fig 2E).

**Figure 4:**
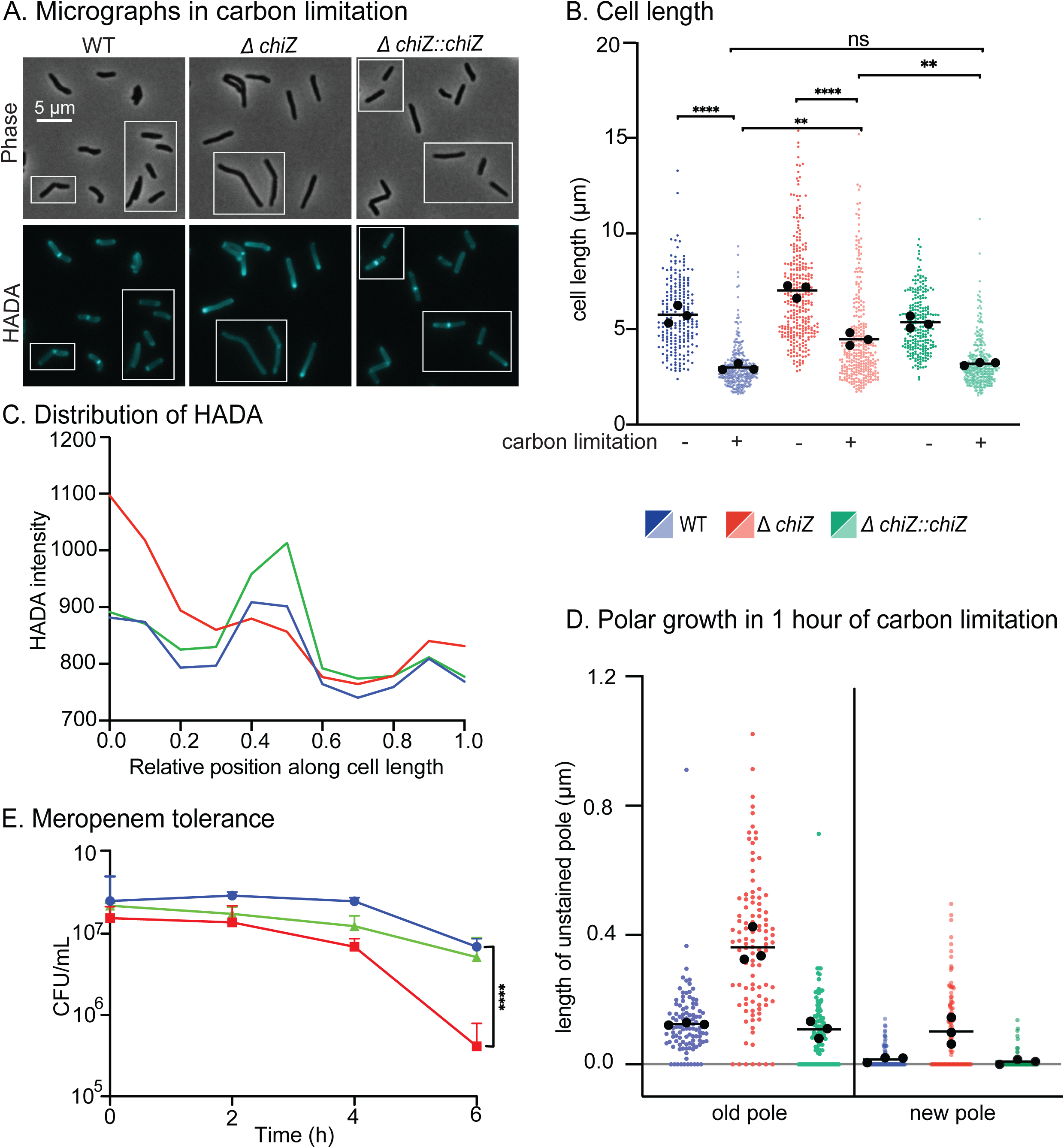
*chiZ* inhibits cell elongation and promotes meropenem tolerance during carbon limitation. **A.** Representative phase contrast and fluorescent micrographs of wild-type mc^2^155, Δ*chiZ* and Δ*chiZ*::*chiZ* strains after carbon limitation in HdB without glycerol and with Tween80 for 4 hours. Cells were stained with HADA to visualize sites of peptidoglycan synthesis at cell poles and septa (pseudocolored cyan). Scale bar represents 5µm and applies to all images. **B.** Cell length distributions of WT, Δ*chiZ*, and complemented Δ*chiZ*::*chiZ* strains after 4 hours of carbon starvation limitation (lighter colors) and in log phase (darker colors). A total of 308 cells per strain were analyzed across three biological replicates in the carbon limitation condition. Black horizontal lines indicate the mean cell length for each condition, and black dots represent the means of individual biological replicates. Statistical analyses were performed as described in the Figure 1 legend. **C.** HADA fluorescence intensity profiles along the cell lengths of WT, Δ*chiZ*, and complemented strains Δ*chiZ*::*chiZ* strains following carbon limitation, from the same image series as A and B. Fluorescence intensity was measured along the longitudinal axis of each cell, with the old pole set to 0 and the new pole set to 1. A total of 308 cells per strain were analyzed across three biological replicates, and the line represents the mean. **D**. HADA pulse-chase analysis of polar growth during reductive division in HdB-Tween. The numbers of poles analyzed at each pole: wild-type (277 old, 277 new), Δ*chiZ* (275 old, 275 new) and Δ*chiZ*::*chiZ* (262 new, 262 old). **E.** Colony Forming Units of WT, Δ*chiZ*, and complemented Δ*chiZ*::*chiZ* strains at time points after transfer to carbon limitation media and addition of 300 µg/ml of meropenem. ****p< 0.0001 at 6 hrs was calculated using two-way ANOVA method.

### Model of ChiZ function

The best characterized homolog of ChiZ is YneA from *B. subtilis*, which has been shown to bind the FtsW-FtsI SEDS-bPBP peptidoglycan synthase complex (27) at the divisome. YneA is thought to work by binding peptidoglycan as it comes out of FtsW and inhibiting further synthesis by FtsW (27). In that same study, Alphafold predictions modeled YneA’s interaction with FtsI_b.s_ and FtsW _b.s.,_ and ChiZ’s interaction with FtsW_Mtb_ and FtsI_Mtb_ (27).

Our data indicate that ChiZ has roles in both division and elongation. In mycobacteria, ChiZ localizes to both the cell poles and midcell (34), the main sites of peptidoglycan synthesis. ChiZ is therefore positioned to influence cell wall synthesis at both sites. We therefore tested if AlphaFold3 also predicts that ChiZ can interact with the SEDS-bPBP complex that is associated with elongation in mycobacteria, RodA and PBPA (55). We found that the prediction of ChiZ’s association with the *Mtb* divisome proteins FtsWIQLB, and with RodA-PBPA both have moderately high interface predicted template modeling (ipTM) scores of 0.69 and 0.65, respectively (Fig.5A,B) (56). Thus, it is possible that ChiZ’s function is mediated through controlling the activity of these peptidoglycan synthase complexes at both the poles and septum. Previous studies have shown that ChiZ affects cell division and interacts with FtsI and FtsQ, two proteins involved in the divisome (35, 48). RodA has been shown to be important in maintaining the mycobacterial cell wall during stress (57), and our work suggests that ChiZ might contribute to this function.

**Figure 5.**
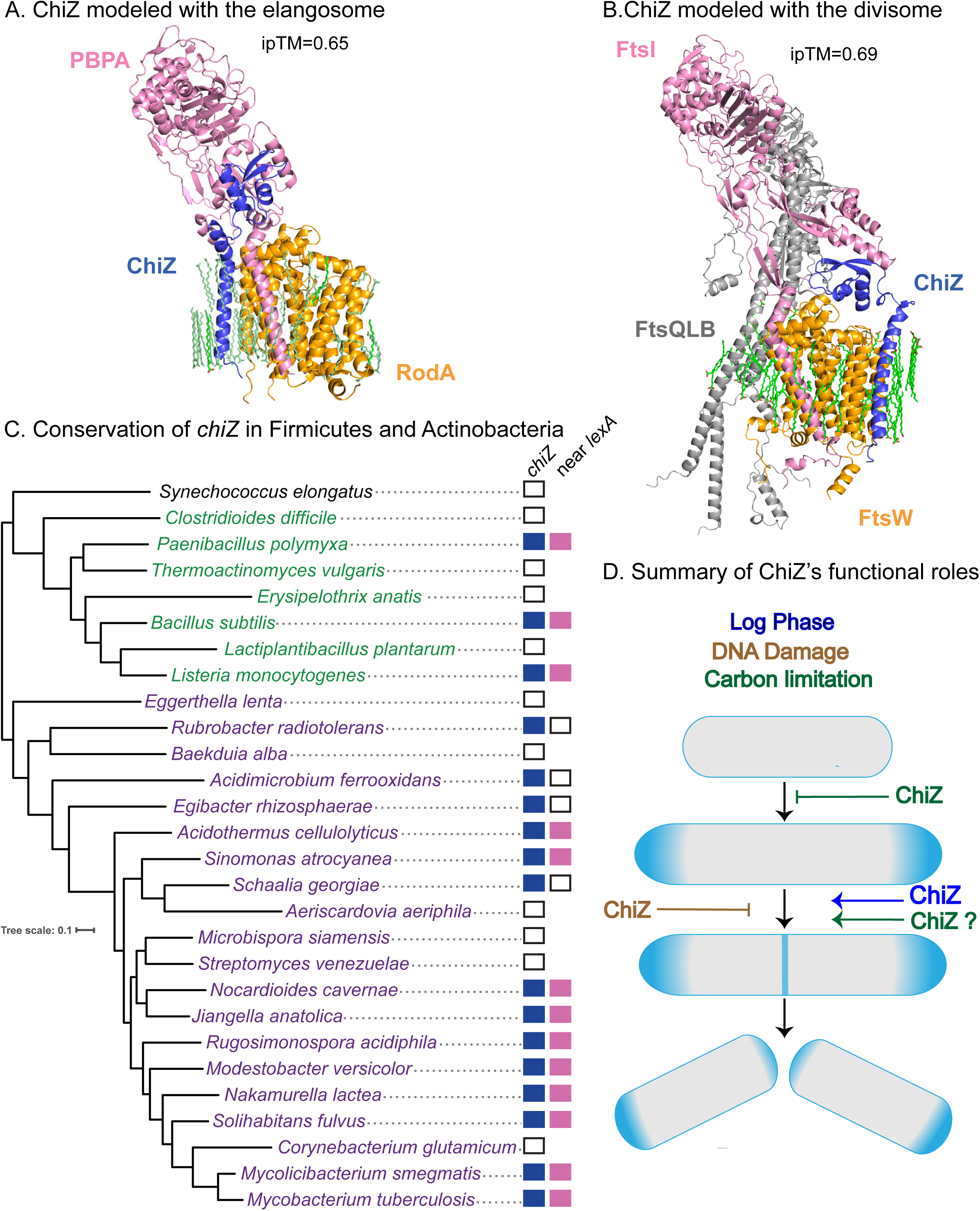
Model of ChiZ function. A. AlphaFold 3 model of ChiZ with PBPA and RodA, all *Mtb* proteins. iPTM value = 0.65. B. AlphaFold 3 model of ChiZ in the FtwIWQLB complex, all *Mtb* proteins. iPTM value = 0.69. For both A and B, palmitic acids are shown in green to mimic the lipid bilayer. Intrinsically disordered regions of each protein were included in the prediction but are hidden here. C. Genomic tree of representative species chosen to represent the diversity of the Firmicute (green) and Actinobacteria (purple) Phyla. The tree is rooted with a Cyanobacterial outgroup species (black). The presence (blue square) or absence (white box) of a *chiZ* / *yneA* ortholog in each genome is indicated. For genomes that contain *chiZ* / *yneA* orthologs, pink squares indicate that it is near *lexA* on the genome – either adjacent or with only one gene intervening. D. A schematic diagram illustrating the roles of ChiZ across the cell cycle. During logarithmic growth, ChiZ promotes normal cell division. During DNA damage, ChiZ inhibits cell division while allowing continued cell elongation, leading to filamentation. Under carbon starvation, ChiZ inhibits cell elongation while permitting reductive division, producing shorter cells.

Homologs of *chiZ* / *yneA* can be found in many species across the Actinobacterial and Firmicute Phyla (Fig. 5C). Many of these homologs are adjacent to or within one gene of *lexA* on the chromosome, like *yneA* in *B. subtilis* and *chiZ* in mycobacteria (Fig. 5C). Our results indicate that ChiZ can be an inhibitor of division when overexpressed (Fig. S1 A) and under DNA damage (Fig.1), but that it functions as an activator of division during log phase growth. Furthermore, ChiZ can also help to inhibit polar elongation during carbon starvation. Figure 5D summarizes these functional roles. This expanded functional repertoire for *chiZ* may be relevant to other species as well.

## Discussion

ChiZ has been described as a DNA-damage induced cell division inhibitor in mycobacteria, largely by functional analogy to YneA in *B. subtilis*, which is an SOS-induced inhibitor of division (34, 58). However, previous studies did not test what happens to cell division during genotoxic stress when *chiZ* is absent. We addressed this directly in *Mycobacterium smegmatis*. We observed that ChiZ contributes some inhibition of cell division during alkylating DNA damage, and appears to be a major inhibitor during UV-induced DNA damage (Fig.1). The results indicate that ChiZ is not the sole inhibitor of cell division during genotoxic stress in mycobacteria. These results are consistent with the finding in *B. subtilis* that the Δ*yneA* strain can still partially inhibit cell division in DNA damage (59), indicating that *B. subtilis* may also have redundant inhibitory mechanisms in DNA damage. One possible alternate inhibitory pathway during DNA damage in mycobacteria is the weakened interaction between SepIVA and FtsQ, preventing divisome activation independent of ChiZ (47). The mechanism through which the SepIVA-FtsQ interaction is destabilized has not yet been identified, but we showed that this is not due to ChiZ (Fig. S2B).

Mycobacteria differ from *E.coli* and *B. subtilis* in their DNA damage responses. In addition to the canonical RecA/LexA-dependent SOS response, mycobacteria have a LexA-independent response controlled by PafBC system, which responds to DNA damage and contributes to repair and survival (16, 60). The redundancy of DNA damage response pathways in mycobacteria suggests that DNA integrity responses are very important in these species and it is perhaps not surprising that there would also be redundancy in the DNA-damage associated cell division inhibition.

TnSeQ screening in WT vs Δ*chiZ* revealed that genes involved in carbohydrate, sulfur, and oxidative metabolism were more important for fitness in the absence of *chiZ* both with and without DNA damage (Fig.3, Table 1). Carbon metabolism has an obvious connection to peptidoglycan metabolism as peptidoglycan is largely carbon. While it is not exactly clear how sulfur and oxidative metabolic pathways are connected to *chiZ*, there are some connections between these pathways and cell wall metabolism more broadly. Sulfur metabolism contributes to the production of mycothiol, an important molecule used in the defense against oxidative stress in mycobacteria (61, 62). In *M. smegmatis*, proteins involved in fatty acids and mycolic acid biosynthesis have been shown to undergo S-mycothiolation during oxidative stress, linking redox regulation to cell envelope metabolism (63). Recently, (64) have shown that disulfide bond formation, which is redox sensitive, is important for the stability of several proteins involved in cell division and cell envelope biogenesis. Since chiZ is involved in the regulation of peptidoglycan synthesis (Vadrevu *et al.*, 2011), it is possible that cells lacking *chiZ* may depend more on sulfur and oxidative metabolism to compensate for changes in the cell envelope. YneA/chiZ homologs are conserved broadly though not universally across the Actinobacterial Phylum, and those homologs may also have functions beyond DNA damage-induced cell inhibition, just like ChiZ (Fig. 5CD).

## Materials and Methods

### Growth and media

All *M. smegmatis* strains were cultured in 7H9 (Becton, Dickinson, Franklin Lakes, NJ, USA) medium supplemented with 5 g/L albumin, 2 g/L glucose, 0.85 g/L NaCl, 0.003 g/L catalase, 0.2% glycerol, and 0.05% Tween 80. Lysogeny broth Lennox plates were used for plating *M. smegmatis* and *E. coli* strains. *E. coli* strains Top10 and XL1-Blue were used for cloning. Antibiotic concentrations used for mycobacterial selection were kanamycin, 25 μg/mL; hygromycin, 50 μg/mL; and zeocin, 20 μg/mL. For *E. coli*, kanamycin, 50 μg/mL; hygromycin 100 μg/mL and zeocin, 25 μg/mL.

### Strain construction

All strains were derivatives of *Mycobacterium smegmatis* mc^2^155. The Δ*chiZ* strain was made using double-stranded recombineering as described (65). We whole-genome sequenced three clones of the Δ*chiZ* strain with SeqCoast, and the clone with the fewest background mutations compared to a wild-type control was used for all subsequent experiments. The complementation vector was made by amplifying the *chiZ* promoter and ORF by PCR, and Gibson cloning into an L5 integrating vector (66). All primers are in Table S4.

### Cell staining

Staining was done as described (47). Cultures were grown to logarithmic phase and stained with 10 μM HADA (Tocris Bioscience) for 15 min with rolling and incubation at 37°C. HADA staining in the carbon limitation experiment was done for two hours. HADA was then washed out followed by resuspension of pellets in 7H9 media. The cells were mounted on HDB agar pads before imaging. Images were either taken live or within 24 h of fixing them. Fixing of cells was performed by resuspending the pellets in phosphate-buffered saline (PBS)-Tween 80 with 1.6% paraformaldehyde solution for 15–20 min, followed by washing and resuspending them in PBS-Tween 80.

### DNA damage assays

Strains were treated with 350 ng/ml of Mitomycin C in log phase and rolled for 5 hours at 37°C. Then 10 μM HADA was added after 4 hours and 45 minutes of Mitomycin C treatment, followed by incubation of cells for an additional 15 minutes after which cells were washed in 7H9 media and mounted for imaging. For UV treatment of the cells, the strains were first grown to OD 0.3, poured into a clean petri dish, exposed to UV in the UV crosslinker box (VWR) with 15 mJ/cm^2^ UV. The cultures were then pipetted back into a culture tube and incubated for 4 hours at 37°C with rolling before imaging. Cells not exposed to UV were used as a control.

### CFU assays

Colony-forming units (CFU) were determined by serially diluting cultures in 7H9 broth, plating onto LB agar and counting colonies. WT, Δ*chiZ*, and Δ*chiZ*::*chiZ* strains were grown in 7H9 broth containing the appropriate antibiotics and maintained in logarithmic phase by successive dilutions. For mitomycin C treatment, cultures were normalized to an OD of 0.05 in fresh 7H9 broth, treated with 350 ng/mL Mitomycin C, and incubated by rolling at 37°C without additional antibiotics. Samples were collected at 0, 3, 6, and 24 hours. For UV exposure, cultures were normalized to an OD of 0.2, and aliquots of 500 μL were transferred into a 24-well plate and exposed to 150 or 750 J/m² UV using a UV crosslinker (VWR). Untreated cultures served as controls, and samples were collected for plating immediately after exposure.

### Growth curves

WT, Δ*chiZ*, and Δ*chiZ*::*chiZ* strains were grown in 7H9 broth and normalized to an initial OD of 0.1. Cultures were transferred into a 96-well plate in the presence or absence of 200 ng/mL Mitomycin C. The plate was incubated at 37°C with continuous linear shaking in a Synergy Neo2 plate reader (BioTek). Absorbance at 600 nm was measured every 15 minutes for 20 hours. Experiments were performed using three independent biological replicates.

### Pulse Chase during logarithmic growth and carbon starvation

Cultures were maintained in logarithmic phase by two successive dilutions on the day before the experiment. Cultures were normalized to an OD of 0.2 in 7H9 broth, supplemented with 10 µM HADA, and incubated by rolling at 37°C for 2 hours. Cells were then washed to remove HADA and resuspended in fresh 7H9 broth without HADA at an OD of 0.2. Cultures were incubated by rolling at 37°C for a 45-minute chase period before fixation and imaging. The same procedure was performed under carbon starvation condition using HdB-Tween medium instead of 7H9.

### Transposon mutagenesis and TnSeq

A Φ MycomarT7 phage stock, which carried the kanamycin-marked Himar transposon was used to create the transposon mutation(67). Saturated transposon libraries of ∼426,000 transductants in WT background and ∼173,000 transductants in ΔchiZ background were created. We then harvested the WT and Δ*chiZ* libraries by scraping the colonies off the plates and resuspending them in growth media. DNA was extracted from a subset of this initial library for TnSeq. Cells from the remaining stock were minimally passaged then exposed to 100 ng/ml of Mitomycin C for 6 hours to cause DNA damage. The samples were then plated, and colonies were then scraped and genomic DNA was extracted from the libraries.

Illumina sequencing of the transposon insertion sites was used to map the transposon junctions. 1 µg of chromosomal DNA was sheared to a median fragment length of 180 bp using a 20 minute incubation with Ultra II FS Enzyme Mix following the protocol from the NEBNext® Ultra™ II FS DNA Library Prep Kit. The DNA was then purified using a QIAquick PCR purification kit. 500 ng of the DNA was then used for end repair and A-tailing using NEBNext Ultra End Repair/dA-Tailing Module Kit(NEB E7546S). Primers for adaptor ligation (Table S4) were annealed with 40 µM MgCl_2_ by decreasing the temperature from 95 to 20°C over 75 minutes. Annealed adaptors were ligated to the repaired and A-tailed DNA using the NEBNExt Ultra II Ligation Module (NEB E7595), and the resulting sample was cleaned using AMPure XP beads. Two sequential PCR amplifications were done to amplify the junctions and to add index sequences and Illumina adaptor sequences to the DNA fragments (Table S4). The first PCR was done with KAPA Hotstart Polymerase for 15 cycles with a 67°C anneal step and an 15 s extension time. The second PCR was done with KOD Xtreme Hotstart Polymerase with a touchdown protocol from 72°C to 65.6°C annealing temperature over 8 cycles, with 30 second extensions at 68°C, and then 8 cycles with a 62°C annealing temperature. AMPure XP beads were used to clean the DNA after each PCR, and the final samples were quantified by Qubit BR. The sequencing was performed in an Illumina HiSeq run using paired end reads.

### TnSeq Data analysis

Read mapping and TnSeq analysis was performed in the TRANSIT program using the resampling analysis pipeline (68), which identified genes that were significantly under or over-represented when comparing two data sets. To functionally characterize the genes found, we used the BLAST Koala tool to find KEGG KO numbers for each gene (69). The KO numbers were then used to find the KEGG BRITE Identifiers for each gene in order to determine their functional category (52, 69).

### Microscopy and data analysis

The images were taken on a Nikon Ti-2 widefield epifluorescence microscope with a Photometrics Prime 95B camera and a Plan Apo 100×, 1.45 numerical aperture lens objective. Cells were immobilized on 1.5% agarose plus 1X PBS medium before taking the images. HADA imaging was taken using a filter cube with a 350/50 nm excitation filter, a 460/50 nm emission filter, and a 400 nm dichroic mirror. All images were processed using NIS Elements software and analyzed using FIJI and MicrobeJ (94) to create cell ROIs and extract fluorescence data from them. To quantify polar elongation, the length of the unstained polar outgrowth following a HADA pulse-chase was measured manually.

### Meropenem sensitivity

Wild type, ΔchiZ, and Δ*chiZ*::*chiZ* strains were grown in Middlebrook 7H9 medium at 37°C. Three biological replicates were used for each strain. Cultures were diluted during growth to maintain the cells in log phase and were normalized to an OD600 of 0.05 before meropenem treatment. Meropenem was added to each bacterial culture at a final concentration of 30 µg/mL in log-phase. For meropenem treatment in carbon limitation, the cultures were grown in 7H9 to log phase, then transferred to HdB no glycerol + Tween80. The cultures were then normalized to OD600 of 0.05 followed by addition of 300 μg/ml of meropenem.

### Phylogenetic and gene conservation analysis

Representative species genome assemblies were obtained from the NCBI RefSeq database. The bacterial comparative genomics tool zDB (70) was used to build a whole genome tree based on concatenated sequences of 92 conserved orthologs. The tree was re-rooted on the outgroup Cyanobacterial species *Synechococcus elongatus* and visualized using iTOL (71). The conservation of *chiZ* homologs was performed using the Orthologous Groups tool and the adjacency to *lexA* was performed using the Plot Region tool in zDB.

